# Ultrasound-to-CT Skull Registration for Transcranial Focused Ultrasound Using a Low-Frequency Imaging Probe

**DOI:** 10.64898/2026.12.17.774889

**Authors:** E. Lubel, J. J. Choi, A. N. Pouliopoulos

## Abstract

Accurate focusing of ultrasound through the human skull relies on computed tomography (CT)-based acoustic modelling and precise knowledge of the transducer’s position and orientation relative to the skull. Current approaches use magnetic resonance imaging-based guidance or optical tracking, requiring additional complex hardware, and introducing millimetre-scale calibration errors. Here, we investigated whether a low-frequency ultrasound imaging probe could determine its own position relative to the skull by imaging the skull surface without external tracking. A phased-array probe (3 MHz) captured B-mode image planes while being rotated 360° about its axis by a robotic arm. Skull surface traces extracted from these images were reconstructed into a three-dimensional surface patch and registered to the CT-derived skull surface using point-to-plane iterative closest point (ICP). To address the sensitivity ICP has to the initial guess, registration was performed from multiple initial poses across the entire skull or a known quadrant, retaining the best fit. In simulation, reliable registration required a patch diameter ≥40 mm, image planes ≤10° apart and surface detection accurate to ∼0.5 mm. With a 40 mm patch and 5° spacing, 90% of simulated registrations were within 3 mm and 3° (median errors 0.3 mm, 0.2°), and a quadrant-restricted search took <1 s. On an ex vivo human skullcap, registration succeeded at 21 of 28 positions (median discrepancy from optical tracking 4.4 mm, 2.0°; reference spread 1.9 mm, 0.35°). This first marker-free self-localisation of an imaging probe on the skull enables ultrasound-based neuronavigation with a single device that both images and treats.

## I. Introduction

**T**RANSCRANIAL focused ultrasound (tFUS) is an emerging non-invasive treatment for neurological disorders and brain tumours, with applications that include thermal ablation, neuromodulation, opening of the blood-brain barrier (BBB), and histotripsy [1]–[5]. Its efficacy and safety depends on the delivery of acoustic energy to the intended target while avoiding surrounding healthy tissue. However, the skull attenuates and aberrates the beam through reflection, refraction and mode conversion at the skull, reducing focal pressure and shifting or broadening the focus [6]–[11]. Patient-specific acoustic models, typically derived from computed tomography (CT), can estimate the phase corrections needed to restore focus [12]–[15]. These corrections are only as good as the registration between the CT skull model and the physical transducer [16], [17], so knowing the transducer’s pose relative to the skull is a prerequisite for reliable tFUS.

In current workflows, this pose is established by magnetic resonance (MR) guidance or external optical tracking. In MR-guided systems, a stereotactic frame is pinned to the patient’s head and seated in a helmet-shaped transducer; MR images acquired with the frame in place are registered to a CT scan of the head, so that the CT skull model, frame and transducer share one coordinate system, and treatment is monitored with MR thermometry [18], [19]. The head must therefore stay fixed in the frame, inside the scanner, from imaging to sonication. Outside the scanner, optical tracking and neuronavigation are cheaper but require calibration and registration across several coordinate systems [20]–[24], and their accuracy depends on tracker geometry, line of sight, fiducial placement and movement of skin-mounted markers [25]– [27]. Even carefully calibrated systems report millimetre-scale errors, and angular errors grow with depth: a 3° orientation error displaces the focus by about 3 mm at 60 mm, before any skull effects [16], [24].

Ultrasound imaging is increasingly taking on roles otherwise filled by MR imaging (MRI) and CT [28]–[30]. In the brain, passive acoustic mapping (PAM) localises microbubble cavitation during BBB opening [31]–[33], including in patients with a phased-array imaging probe on a portable system [34], and a single imaging array can both open the BBB and map the resulting cavitation [35], [36]. Pulse-echo data can also characterise the skull itself, yielding 3D surface profiles [37] and estimates of thickness and sound speed [38]–[40]. Yet portable tFUS systems still rely on optical neuronavigation for positioning.

Registering the skull surface extracted from ultrasound to a skull model could provide this pose directly, with no external tracking at treatment time. Previous work did so with custom sparse hemispherical arrays. O’Reilly et al. [41] registered CT skull surfaces to pulse-echo data from a standalone 128-element, 11 MHz array (0.9 *±* 0.2 mm, 0.8 *±* 0.4° relative to landmark-based registration on ex vivo skullcaps). Crake et al. [42] fitted a dual-mode 5 MHz array into a clinical MR-guided transducer and localised an MRI-derived skull model to within 1.9 mm and 2.0° in a single trial. Finally, Deng et al. [43] integrated an 11 MHz localisation array into a multi-frequency therapy array (1.4 *±* 0.4 mm, 2.1 *±* 0.2°). Although their skull models and reference standards differ, these studies establish feasibility. However, each relies on a custom array spanning a hemisphere around the head, which does not transfer to compact transducers, and each optimises locally with rotation bounded to a few degrees, so requires a close initial pose. Where these arrays also monitor treatment, they do so with bespoke sparse receivers rather than the conventional imaging probes typically used for cavitation mapping.

Recently, B-mode imaging in two orthogonal planes was integrated into a hemispherical therapy array to improve the skull registration [44]. In simulations of one skull at 25 poses, each registered by local ICP from a manual initial pose, imaging profiles alone gave the best translational but worst rotational accuracy, as line-like features do not fully constrain the orientation of a smooth skull; fusion with pulse-echo data gave the best overall accuracy. It therefore remains unknown whether a free-standing, clinically available imaging probe can recover its pose from a small patch of skull surface alone, without a close initial estimate, and then serve for treatment monitoring.

Here, we localise a low-frequency imaging probe relative to the skull using only its own images of a small patch of skull, without external tracking. We envisage a compact tFUS system in which such a probe, fixed to the therapy transducer, first registers itself to the CT skull model and then monitors treatment using passive acoustic mapping or other methods. We rotated a P4-2v phased-array probe about its axis with a 7-DoF robotic arm and combined the B-mode planes into a dense patch of outer skull surface, hypothesising that the curvature of even a small patch constrains both position and orientation. As the patch covers only a small fraction of the skull, we addressed this partial-to-whole registration problem with a multi-start ICP search that requires no close initial pose, evaluated both with no prior knowledge of the patch location and with only its skull quadrant known (e.g. left frontal), as is typically available clinically. Using simulations with an experimentally derived noise model, we determined how acquisition and registration parameters affect success rate, accuracy and runtime, establishing design requirements for reliable registration. We then validated the approach ex vivo on a human skullcap against AprilTag-based optical tracking.

## II. Methods

### A. CT skull model

Simulations and experiments shared the same reference skull model (a CT of an ex vivo human skullcap). The skull (90-year-old male) was obtained from Science Care Limited (Phoenix, USA) and processed and stored at King’s College London under HTA Anatomy Licence No. 12778. The specimen was fully anonymised and used in accordance with the donor’s consent for research purposes and the applicable HTA requirements. No additional ethical approval was required for these experiments. The skullcap was cleared of flesh and cleaned, then scanned on a SOMATOM Force CT scanner (150 kV, Br69 kernel, 0.6 mm voxels, 0.6 mm slices). In MATLAB, Hounsfield units were converted to density using an electron density phantom for calibration and the density volume was thresholded at 1200 kg/m^3^ to segment the skull; as the only surrounding medium was water (*≈*1000 kg/m^3^), the segmentation is insensitive to the exact threshold. The outer skull surface *S* was defined by the highest skull voxel in each (*x, y*) column, and was interpolated and smoothed to remove staircasing. All poses are expressed in a CT frame with its origin on the skull, *x* anterior-posterior, *y* medial-lateral and *z* cranial.

### B. Experimental set-up

The skull was placed in a tank of degassed, deionised water, and the probe was positioned by an xArm7 robotic arm (UFactory, Shenzhen, China) (Fig. 1(e)). Skull and probe holders were designed in Autodesk Fusion as negatives of the skull CT and of a 3D scan of the probe (≤75 µm resolution; Printing Portal Limited, Dartford, UK), so that each object seats in a unique pose, and were 3D printed (Fig. 1(a)–(d)). Each holder carries two AprilTags (40 × 40 mm, 5 mm border) above the water surface, with their poses relative to each other and to the object known from the CAD models.

**Fig. 1.**
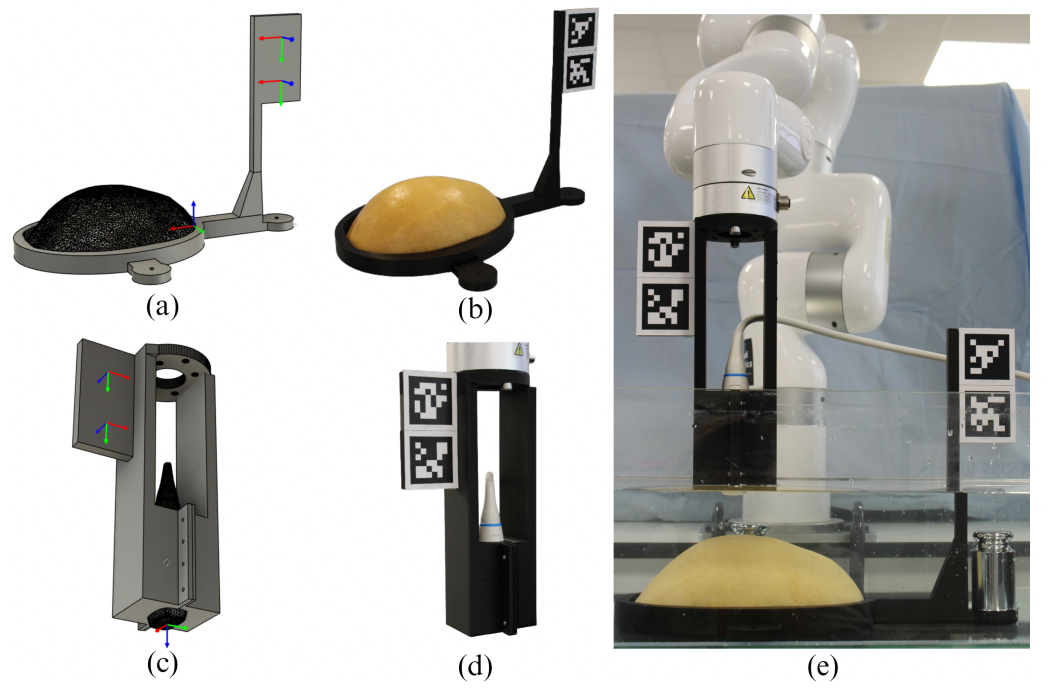
Experimental hardware. Holders were 3D printed as negatives of the skull CT and a 3D scan of the probe, so each object seats in a unique pose, known relative to its two AprilTags; three cameras track the tags above the water to give the reference probe pose. (a) Skull holder design, showing the skull origin and AprilTag frames. (b) Printed skull holder with skull and AprilTags. (c) Probe holder design, showing the probe centre and AprilTag frames. (d) Printed probe holder with the P4-2v probe. (e) Set-up: the skull in the water tank, with the probe positioned by the robotic arm and the AprilTags above the water.

#### 1) Ultrasound acquisition

Data were acquired with a Verasonics 64-element Vantage system (Verasonics Inc., Kirkland, WA, USA) and a P4-2v phased-array probe (3 MHz centre frequency, 64 elements, 0.3 mm pitch). A custom script synchronised acquisition with the robot: after each acquisition, the arm’s seventh joint rotated the probe by *θ*° about its axis, and the next acquisition followed after a 2 s delay to allow the water to settle. Rotating up to (180° *− θ*) gave 180°*/θ* planes, each extending to both sides of the axis, so together they covered 360° (Fig. 2(b)–(d); supplementary video 1). The value of *θ*° used for experiments was chosen from the simulations (Section III-A.4). Each acquisition used 21 diverging-wave transmissions steered over ±5° to widen the field of view, beamformed by delay-and-sum (Hanning apodisation, speed of sound 1480 m/s) with coherence-factor weighting [45], [46], coherently compounded and log-compressed to a 60 dB dynamic range.

**Fig. 2.**
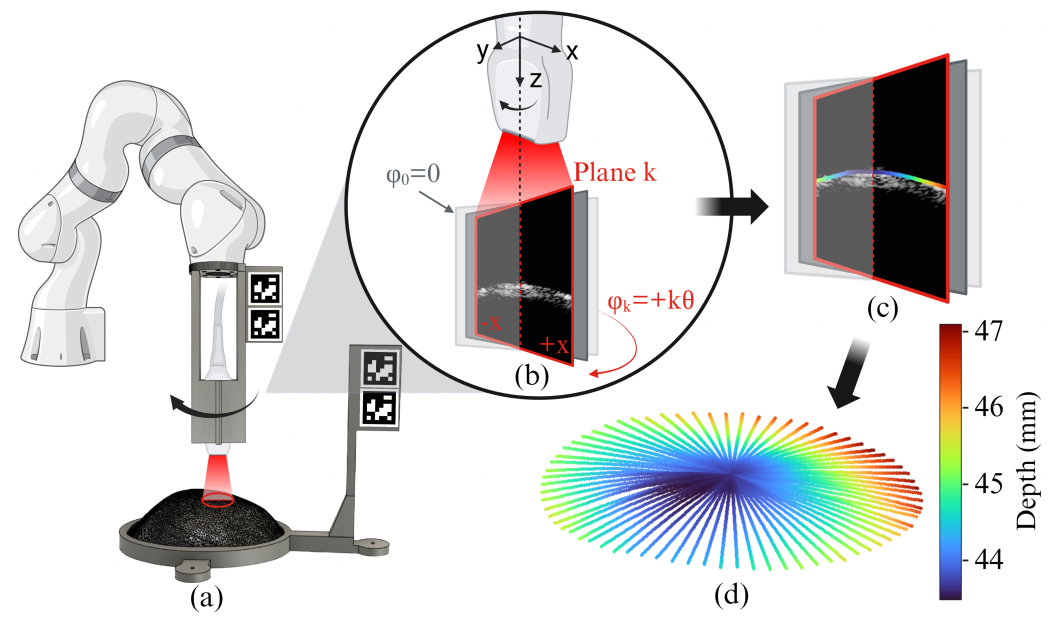
Rotational acquisition with a P4-2v phased-array probe (3 MHz). (a) The probe, held approximately normal to the skull (judged from the B-mode image), was rotated about its beam axis ***z*** by a robotic arm. (b) B-mode images were acquired at rotation angles ***φ***_***k***_ **= *kθ*** (***θ* = 5**^***°***^ in experiments), with ***φ*** increasing clockwise when viewed from the probe. (c) The outer skull surface was extracted from each image by column-wise normalisation and thresholding. (d) The surfaces from all planes were combined in 3D to form the patch. Each profile was mapped to **(*x* cos *φ***_***k***_, ***x* sin *φ***_***k***_, ***z*)**, so the **+*x*** half of plane ***k*** lies at azimuth ***φ***_***k***_ and the ***−x*** half at ***φ***_***k***_ **+ 180**^***°***^. In (c) and (d), colour shows depth ***z*** from the probe (red: further; blue: closer). Created in BioRender.

#### 2) Skull-surface extraction

The outer skull surface was extracted from each image by column-wise first-crossing thresholding, following Kuntz et al. [38]. Each column was normalised to [0, 1] to compensate for lateral variation in signal amplitude, and the first pixel from the probe with intensity ≥0.8 of the column maximum was taken as the surface. A high relative threshold rejects weaker echoes from the water above the skull, while still detecting the leading edge of the outer-table reflection rather than its peak. Missing detections were interpolated linearly, and the profile was smoothed by robust locally weighted regression (3 mm window) to suppress isolated bright artefacts (Fig. 2(c)). Each profile, with lateral positions *x*_*i*_ and depths *z*_*i*_, from the *k*-th plane (*φ*_*k*_ = *kθ*) was mapped to (*x*_*i*_ cos *φ*_*k*_, *x*_*i*_ sin *φ*_*k*_, *z*_*i*_) in the probe frame. The resulting star-shaped point cloud is the *patch P* (Fig. 2(d)).

### C. Reference poses from optical tracking

Three Intel RealSense D435 RGB-D cameras (Intel Corporation, Santa Clara, CA, USA) [47], each seeing all four tags, recorded at 1280 *×* 720 pixels and 30 fps, with depth aligned to colour. Intrinsics were calibrated with a checkerboard (12 *×* 9, 15 mm squares), and lens distortion was corrected. Tags (tag36h11) were detected with pyapriltags; each tag’s 6-DoF pose was averaged over 30 frames (1 s), with its *z*-translation replaced by the depth in a 5 *×* 5 pixel window at the tag centre. A joint Perspective-n-Point (PnP) pose was also estimated from each holder’s two tags, with *z* set to the median of their depths, as this is less sensitive to localisation error in a single tag. Each camera, *C*_*i*_, therefore gave three pose estimates per holder (two single-tag, one joint), 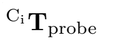 and 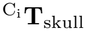, and the probe pose in the skull frame was

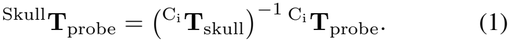

Pairing every probe estimate with every skull estimate gave nine transforms per camera (Fig. 3(a)). These were combined into one camera estimate (Fig. 3(b)) by taking the component-wise median of the translations and, for rotation, the medoid: the one of the nine observed rotations that is closest overall to the other eight, measured by the angle between each pair. Unlike an averaged rotation, the medoid is always a real observed rotation and, like the median, is robust to an outlying estimate.

**Fig. 3.**
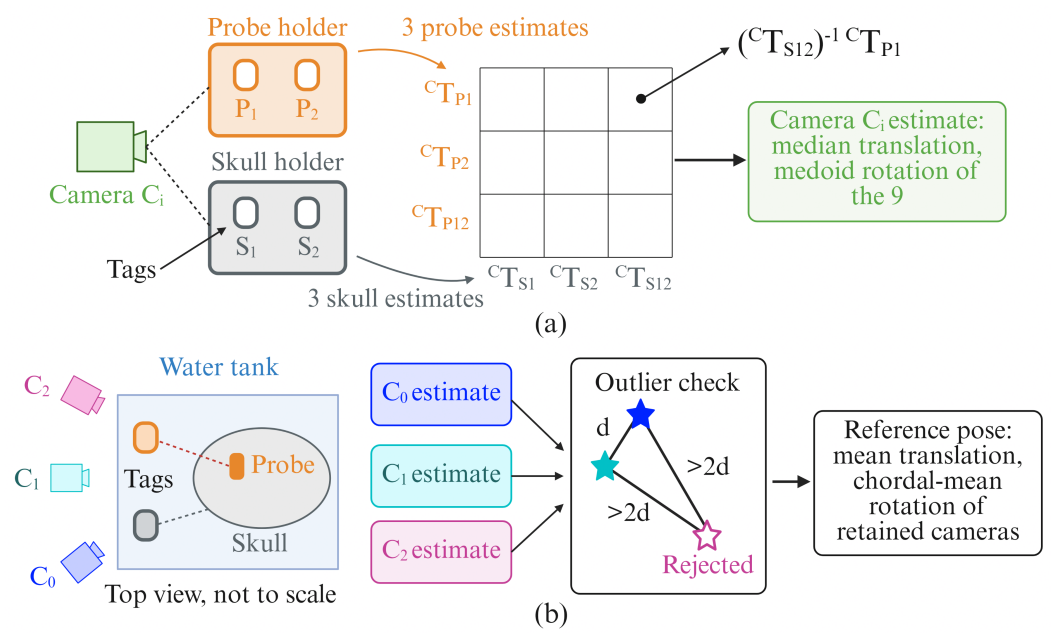
AprilTag optical tracking, used as the experimental reference. (a) Each camera ***C***_***i***_ sees two tags on the probe holder (***P***_**1**_, ***P***_**2**_) and two on the skull holder (***S***_**1**_, ***S***_**2**_). Each tag gives an estimate of its object’s pose in the camera frame through the fixed tag-to-object offsets from the CAD models. A joint PnP solution from both tags of a holder gives a third estimate (***P***_**12**_, ***S***_**12**_). Pairing every probe estimate ^***C***^***T***_***P***_ with every skull estimate ^***C***^***T***_***S***_ gives nine probe-to-skull poses, (^***C***^ ***T***_***S***_)^***−*1 *C***^ ***T***_***P***_ (Eq. (1); one cell shown). These are combined by the component-wise median translation and the medoid rotation. (b) Three cameras (***C***_**0**_– ***C***_**2**_) view the tags above the water (top view, not to scale). A camera is rejected if its probe position is more than twice as far (***>* 2*d***) from each of the other two as those two are from each other (***d***). The retained estimates are averaged (mean translation, chordal-mean rotation) to give the reference pose.

A camera was rejected as an outlier if its translational distance to both other cameras exceeded twice the distance between those two (Fig. 3(b)). The retained estimates were fused with equal weights, averaging translations and taking the chordal mean of rotations (the mean rotation matrix projected onto *SO*(3)). Because this fused pose carries measurement uncertainty, we call it the *reference pose* rather than ground truth.

### D. Surface-detection noise model

To give the simulations realistic noise, surface-detection error was measured experimentally. Twenty single-plane images (no rotation) were acquired at different positions around the skull, and the surface was extracted as in Section II-B.2. For each image, the CT density volume was resampled in the imaging plane predicted by each of the 27 candidate poses (nine per camera, before fusion; Fig. 3(a)), and the candidate whose CT outer surface best matched the detected surface was automatically selected to minimise the influence of tracking error (Fig. 4). The distance between the detected and CT surfaces under this pose gave a surface-detection error of 0.05 ± 0.47 mm (mean ± SD). This spread is comparable to the axial resolution of the imaging system: at *≃* 3 MHz, the wavelength in water is *≃* 0.5 mm, and for a 2-cycle transmit pulse the axial resolution (half the spatial pulse length) is of the same order. The negligible mean indicates no systematic depth bias, so detection noise in the simulations was by default modelled as zero-mean with *σ* = 0.47 mm.

**Fig. 4.**
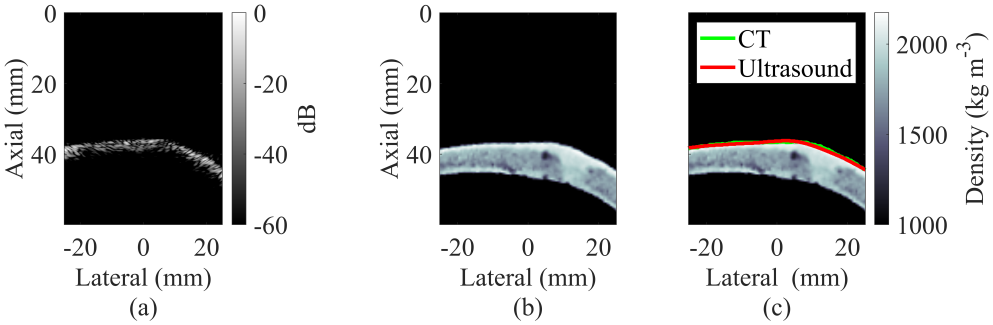
Quantifying surface-detection error. (a) Compounded, coherence-factor-weighted B-mode image (21 transmissions). (b) CT density resampled in the imaging plane predicted by AprilTag tracking. (c) The surface detected from ultrasound compared with the CT outer surface. Over 20 images their difference was **0.05 *±* 0.47** mm (mean ***±*** SD), used as the default simulation noise.

This estimate is uncertain in both directions: selecting the best-matching pose absorbs part of the detection error, whereas residual tracking error inflates it. Moreover, the simulations applied errors independently at each point, whereas real errors are likely spatially correlated, distorting the surface coherently rather than partly averaging out in ICP. Registration was therefore further evaluated over a range of noise SDs (Table I).

**TABLE I.** Parameters varied in simulation, grouped by the part of the system they constrain. One parameter was varied at a time, with the others at their default (bold) values, which were also used in the experiment. Step size: spacing between icp start points.

| Group | Parameter (unit) | Symbol | Tested values |
|---|---|---|---|
| Acquisition | Plane spacing (°) | *θ* | 2.5, **5**, 10, 20, 30, 60, 90 |
|  | Patch diameter (mm) | *D* | 20, 30, **40**, 50, 60 |
| Imaging | Noise SD (mm) | *σ* | 0, 0.25, **0.47**, 0.75, 1 |
| Registration | Step size (×*D*) | *s* | 0.1, 0.3, **0.5**, 0.7, 0.9 |
|  | Initial rotations | *N*<sub>angle</sub> | 1, 2, **4**, 6, 8, 12 |
|  | Search region | – | **Quadrant**, full skull |

### E. Simulation

Simulated patches were generated from the CT. A random point on the CT outer surface was accepted if a circular patch of diameter *D* around it, measured in the local tangent plane, lay entirely within the skullcap. The simulated probe was placed 50 mm from the point along the local surface normal, facing the skull, approximating the tFUS delivery distance [34], [48], so the true probe pose is known exactly. To reproduce rotational acquisition, the patch was sampled along planes through its centre at angles 0, *θ*, …, 180° *− θ*, interpolating surface height from the CT at the experimental lateral sampling interval. Independent, zero-mean noise with SD *σ* mm was added to each point along the probe axis, and the patch *P*, expressed in the probe frame, was registered to the CT (Section II-F).

### F. Registration

In both simulation and experiment, the CT outer surface *S* is the fixed target and the patch *P*, expressed in the probe frame, is the moving source, so the rigid transform that maps *P* onto *S* is the probe pose in the CT frame. Because the patch covers a small part of a smooth, roughly symmetric skull with few distinctive features, feature-based global registration (e.g. FPFH [49] with RANSAC [50]) is poorly suited: local descriptors are weakly discriminative on smooth surfaces, and feature-based pipelines degrade rapidly at low overlap [51]. We instead used an exhaustive multi-start point-to-plane ICP (Fig. 5). Test points were placed over the search region at spacing *s*. At each point, the patch was placed with its probe axis along the skull normal, and *N*_angle_ evenly spaced rotations about that axis were evaluated. Each initialisation was refined by ICP, and among the results with fitness (the fraction of patch points with a correspondence) *>* 0.5, the one with the lowest inlier RMSE was selected.

**Fig. 5.**
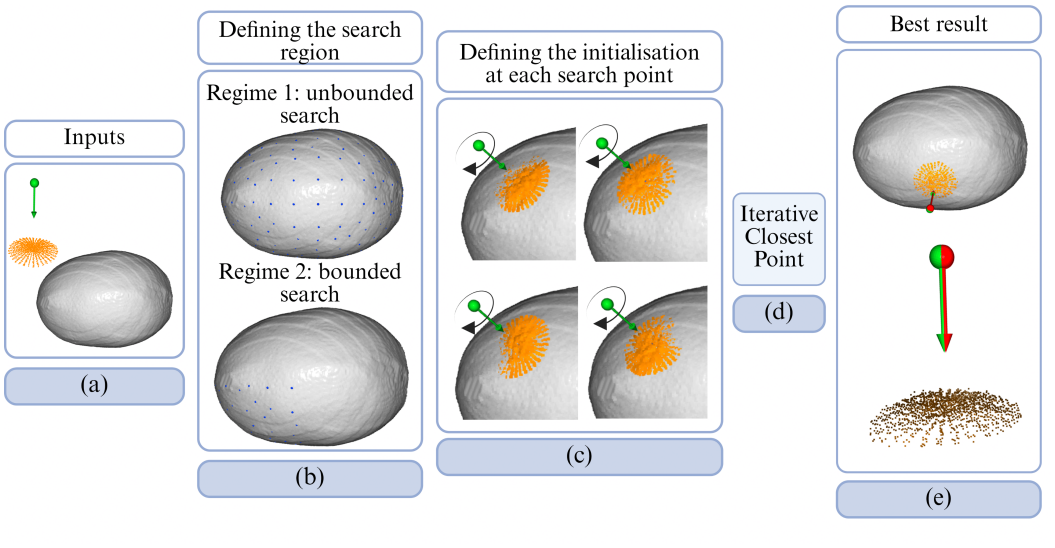
Registration by multi-start ICP. (a) Inputs: the CT outer skull surface and a patch of skull-surface points in the probe frame (here simulated, diameter ***D* = 40** mm). (b) Test points are placed over the search region at spacing ***s*** (here **0.5*D* = 20** mm). The search region is either the full skull in the unbounded case (top), or the relevant skull quadrant in the bounded case (bottom, quadrant: left frontal). (c) At each test point, the patch is aligned with the skull normal and rotated in steps of **360**^***°***^***/N***_angle_ (here ***N***_angle_ **= 4**). (d) Point-to-plane ICP is run from each initialisation. (e) Among results with fitness ***>* 0.5** (fraction of patch points with a CT point within 5 mm), the one with the lowest RMSE gives the estimated probe pose (green), shown with the true pose (red); here the probe-position error ***e***_***t***_ **= 0.73** mm and the beam-axis angle error ***e***_***R***_ **= 0.4**^***°***^.

Two search regimes were tested: unbounded, in which the patch may lie anywhere on the skull, and bounded, in which the skullcap quadrant containing the patch is known (quadrants defined by the skullcap midpoints). The bounded regime is clinically realistic, because the probe is placed according to the tFUS target. Normals were estimated and ICP was run with Open3D (point-to-plane, maximum correspondence distance 5 mm, at most 100 iterations, stopping when changes in fitness and RMSE fell below 10^*−*6^), with test points processed in parallel on 6 CPU threads of an Intel Core i7-13850HX laptop processor (2.1 GHz base clock, 64 GB RAM).

### G. Simulation evaluation

The parameters in Table I fall into three groups: acquisition (*θ, D*), set by the probe and scanning protocol; imaging (*σ*), set by beamforming and surface extraction; and registration (*s, N*_angle_, search region). Each was varied one at a time, others at their defaults, with 100 repeats per configuration, each with a new random patch location and noise realisation. A parameter’s *operating range* is defined as the settings whose success was not significantly lower than at the default.

Performance was assessed at the probe origin, the quantity relevant to tFUS guidance, using the translational and rotational errors

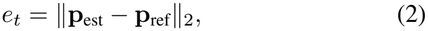

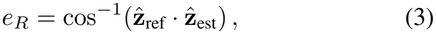

where **p** is the probe position and 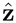 is the unit vector along the probe’s beam axis (the third column of the probe rotation matrix **R**). *e*_*R*_ is the angle between the reference and estimated beam axes. It does not count rotation about the beam axis, which leaves an on-axis focus where it is. A registration was successful if *e*_*t*_ < 3 mm and *e*_*R*_ < 3°. These pragmatic thresholds are comparable to the millimetre-scale errors of current tracking approaches (a 3° error displaces the focus by about 3 mm at 60 mm depth [16]). We report the success rate, *e*_*t*_ and *e*_*R*_ over successful cases, and runtime.

Success rates are reported with 95% Wilson score confidence intervals. Within each sweep, the success rate at each setting was compared with the rate at the default by Fisher’s exact test, with Holm correction for the multiple comparisons in each sweep; adjusted *p <* 0.05 was considered significant. *e*_*t*_, *e*_*R*_ (among successful runs) and runtime were summarised as median and interquartile range and assessed descriptively for trends, with no formal hypothesis testing. Because each run used a new random patch location, runs were treated as independent.

### H. Experimental evaluation

Rotational scans of an ex vivo skullcap in water, without scalp or other soft tissue, were acquired at 28 probe positions (about seven per quadrant), with the probe roughly normal to the skull at about 5 cm. Each patch was registered at the operating point set by the simulations (Section III-A.4), and the registered and reference poses were compared using *e*_*t*_ and *e*_*R*_ (Eqs. (2)–(3)), reported as median and interquartile range (IQR), overall and per quadrant.

#### 1) Reference uncertainty

Because the reference pose is itself an estimate, experimental *e*_*t*_ and *e*_*R*_ measure the discrepancy between two estimates, not registration error alone. To quantify the reliability of the reference, we computed at each position the cross-camera spread: the RMS translational and angular deviation of the retained camera estimates from the fused pose. This captures view-dependent errors, such as tag-corner localisation noise and planar pose ambiguity, but not errors common to all cameras, such as tag-to-object calibration error, so it is a lower bound on the reference error.

#### 2) Definition of success

The simulation criterion cannot be applied experimentally, as the cross-camera spread alone is of comparable size and common-mode errors are unquantified. A registration was instead counted as a failure if *e*_*t*_ ≥ 10 mm or *e*_*R*_ ≥ 10°. This identifies gross failures (ICP converging to the wrong location) rather than grading accuracy, and lies well above the spread at every position, so no failure can be explained by tracking error alone.

## III. Results

We first used simulations to find the acquisition, imaging and registration settings needed for reliable registration, then tested the chosen operating point on ultrasound scans of an ex vivo skullcap, against optical tracking.

### A. Simulation: design requirements for a self-localising probe

Simulated patches were sampled from the CT at random locations with added noise, so the true pose was known. Each parameter in Table I was varied in turn (a *sweep*), with the others at their defaults (*D* = 40 mm, *θ* = 5°, *σ* = 0.47 mm, *N*_angle_ = 4, *s* = 0.5*D*, quadrant search) and 100 runs per setting. A run was successful if the estimated probe position was within 3 mm (*e*_*t*_) and its beam axis within 3° (*e*_*R*_) of the truth; errors are reported for successful runs only. Success at each setting was compared with the default by Fisher’s exact test with Holm correction. The default, repeated in every sweep with new random locations, succeeded in 88–93% of runs, consistent with the *±*6 percentage-point 95% confidence interval expected from 100 runs.

#### 1) Success rate

Success depended most strongly on patch diameter (*D*), surface-detection noise (*σ*) and the angle between imaging planes (*θ*) (Fig. 6(a)–(c)). It rose from 29% at *D* = 20 mm to 90% at 40 mm and 100% at 60 mm; the smallest two patches tested were significantly less successful than the default (*p <* 0.001 and *p* = 0.017), and the 60 mm patch significantly more (*p* = 0.005), whereas 50 mm did not differ from 40 mm. Success remained at 88% or above up to the measured noise level (*σ* = 0.47 mm), with no significant gain at lower noise (97% without noise, *p* = 0.057), then fell significantly, to 53% at 0.75 mm and 34% at 1 mm (both *p <* 0.001). For *θ ≤* 10° success was 81–89%, with no significant difference between these angles; from 20° it was significantly lower (*p <* 0.001), declining to 12% at 90°. Trying a single rotation of the patch about its axis at each ICP start point (*N*_angle_ = 1) succeeded in only 40% of runs and two in 71% (both *p <* 0.001), whereas four, six, eight and twelve did not differ (92–95%; Fig. 6(d)). Bounding the search to the correct skull quadrant rather than the full skull did not change success (89% vs. 88% unbounded, *p* = 1; Fig. 6(e)). Spacings between ICP start points (*s*) up to 0.5*D* gave statistically indistinguishable success (90–94%), which fell significantly at 0.7*D* (76%, *p* = 0.041) and 0.9*D* (67%, *p <* 0.001; Fig. 6(f)).

**Fig. 6.**
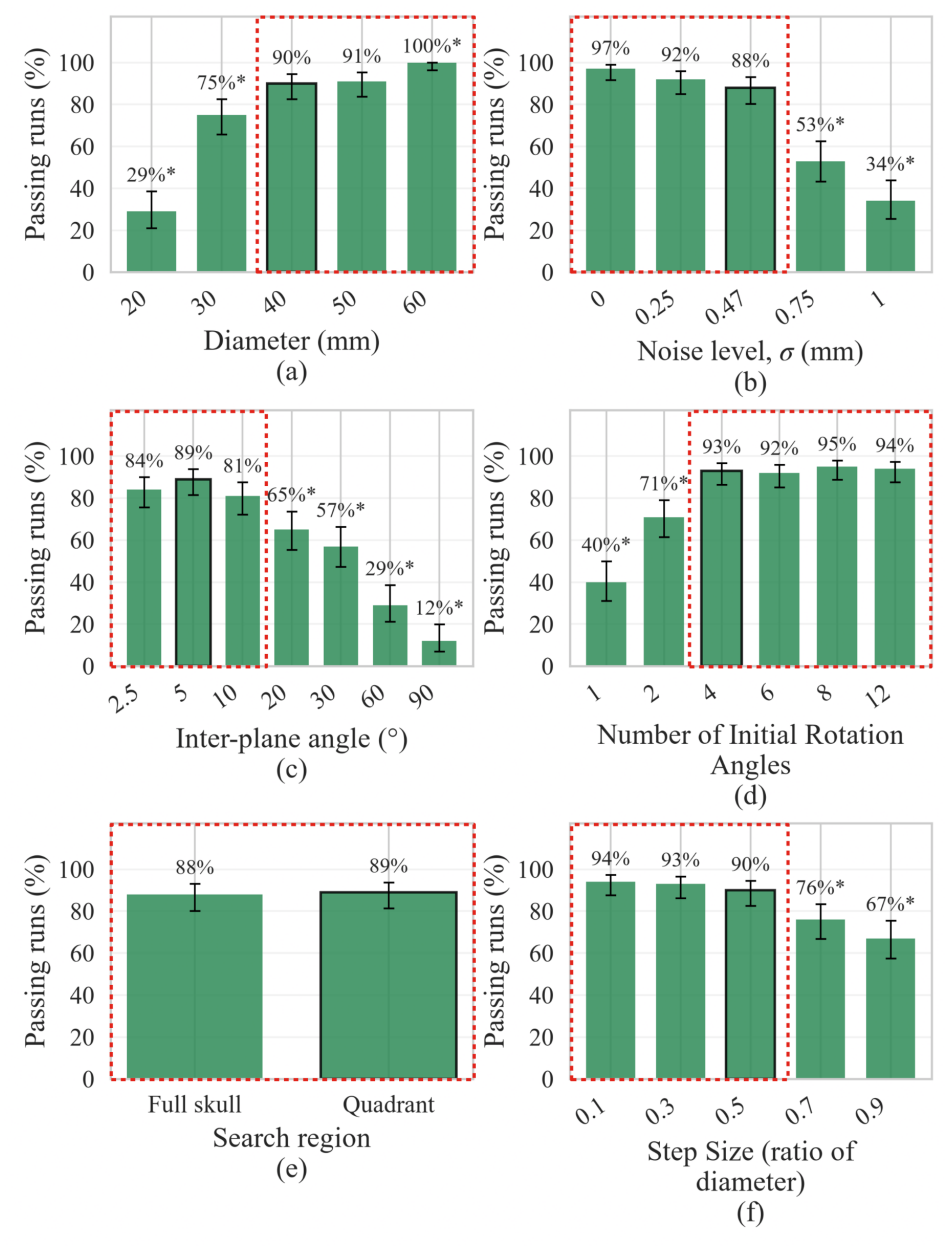
Simulated registration success rate (probe-position error ***e***_***t***_ **<** 3 mm and beam-axis error ***e***_***R***_ **<** 3°; 100 random patch locations per setting) against (a) patch diameter ***D***, (b) surface-detection noise SD ***σ***, (c) angle between imaging planes ***θ***, (d) initial rotations per ICP start point ***N***_angle_, (e) search region and (f) spacing between start points ***s***. One parameter was varied at a time, the others at their defaults (outlined bars: ***D* =** 40 mm, ***σ* =** 0.47 mm, ***θ* =** 5°, ***N***_angle_ **= 4**, quadrant, ***s* = 0.5*D***). Red dashed box: operating range (success not significantly below the default). Error bars: 95% Wilson confidence intervals. *: significantly different from the default (Fisher’s exact test, Holm-corrected, ***p <* 0.05**).

#### 2) Registration error

Among successful runs, median errors were below 1 mm and 0.5° in every setting (Fig. 7) and followed the same trends as success rate. Increasing *D* from 20 to 60 mm reduced median *e*_*t*_ from about 0.6 to 0.2 mm and *e*_*R*_ from 0.45° to 0.1°. Errors were close to zero without noise and about 0.7 mm and 0.45° at *σ* = 1 mm. Increasing *θ* from 2.5° to 90° raised median *e*_*t*_ from about 0.3 to 0.9 mm and *e*_*R*_ from 0.15° to 0.5°. *N*_angle_, search region and step size had little effect on accuracy (medians about 0.2–0.35 mm and 0.15–0.2°).

**Fig. 7.**
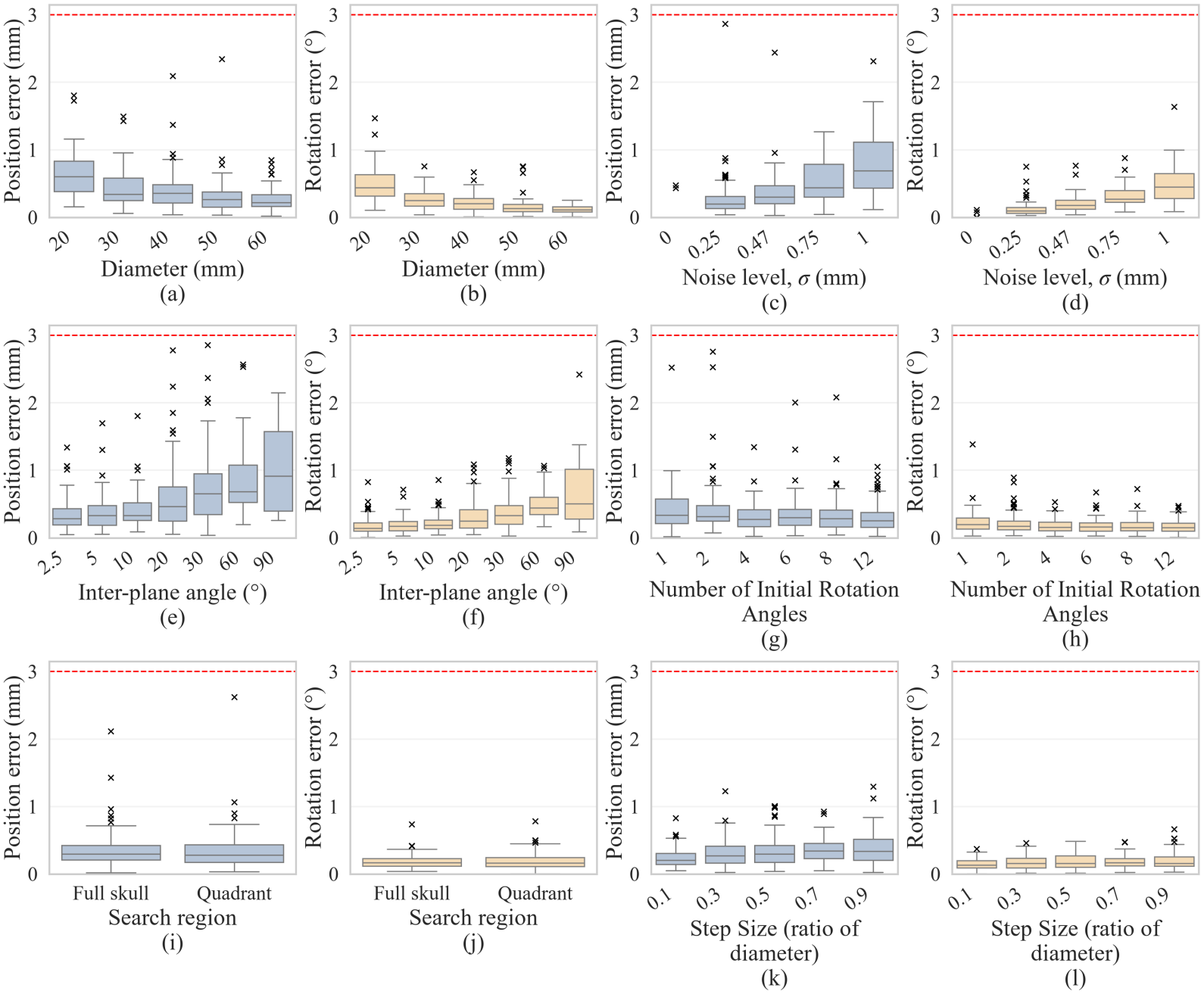
Error of successful simulated registrations (***e***_***t***_ **<** 3 mm, ***e***_***R***_ **<** 3°): probe-position error ***e***_***t***_ (mm, blue) and beam-axis angle error ***e***_***R***_ (degrees, orange) against (a, b) patch diameter ***D***, (c, d) noise SD ***σ***, (e, f) plane spacing ***θ***, (g, h) initial rotations ***N***_angle_, (i, j) search region and (k, l) start-point spacing ***s***, each varied with the others at their defaults. Boxes show median and IQR, whiskers 1.5 × IQR, crosses outliers; red dashed lines show the success thresholds. The number of runs per box follows the success rates in Fig. 6.

These errors are conditional on success: in the hardest conditions (*D* = 20 mm, *σ* = 1 mm, *θ* = 90°) they describe a small, selected subset of runs, some near the thresholds, and should be read with the success rates above.

#### 3) Runtime

Runtime (6 CPU threads of a laptop processor) depended mainly on the registration parameters (Fig. 8). Median runtime fell from about 18 s at *s* = 0.1*D* to under 1 s at 0.5*D* and above, rose roughly linearly with *N*_angle_ (from 0.3 s with one rotation to 2.7 s with twelve), and fell fourfold, from 3.6 s to 0.9 s, when the search was bounded to one quadrant. It also fell with *D* (from 2.5 s at 20 mm to 0.65 s at 60 mm), because *s* scales with *D* and larger patches need fewer test points, and with *θ* (from 1.0 s to 0.6 s), as there are fewer points to register. Noise had no clear effect.

**Fig. 8.**
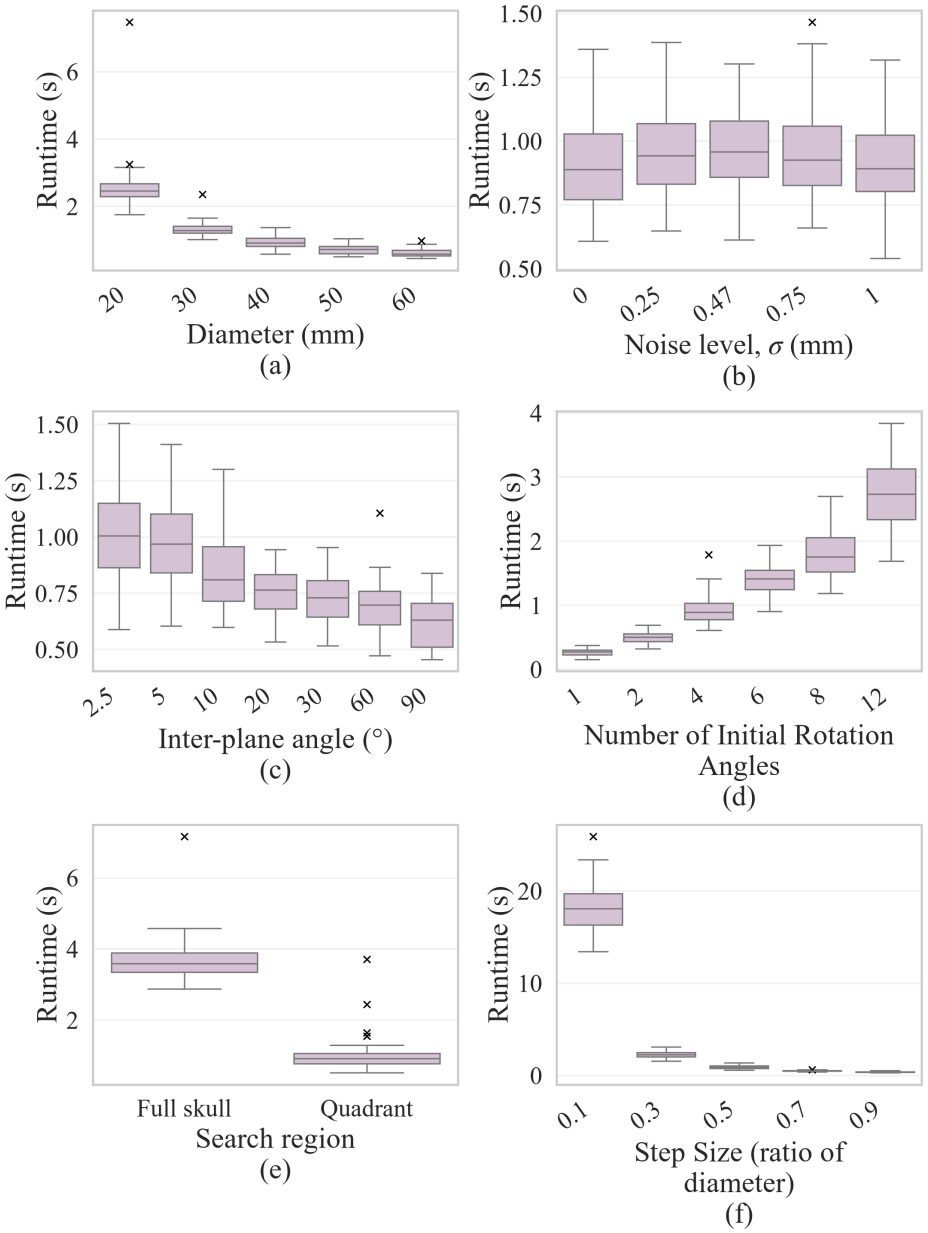
Runtime of all simulated registrations, successful or not (6 CPU threads, laptop), against (a) patch diameter ***D***, (b) noise SD ***σ***, (c) plane spacing ***θ***, (d) initial rotations ***N***_angle_, (e) search region and (f) start-point spacing ***s***. Boxes: median and IQR; whiskers: 1.5 × IQR; note the different y-axis scales.

#### 4) Design requirements and operating point

The operating ranges, the settings whose success was not significantly below the default (Fig. 6, red boxes), define the requirements for reliable self-localisation. The acquisition must give a patch of at least 40 mm with inter-plane angles of at most 10°, i.e. at least 18 planes. The skull surface must be detected to within about 0.5 mm; success fell steeply at higher noise. Registration needs at least four initial rotations and a step size of at most 0.5*D*, while bounding the search to the known quadrant cut runtime fourfold without affecting success or accuracy. The experiment used the default (bold) values in Table I, which lie within every operating range. *D* = 40 mm was the largest patch within the probe’s field of view at 5 cm using diverging wave transmission; a larger patch would need a wider aperture, a wider emission angle or a greater probe-to-skull distance. *θ* = 5° was used because it had the highest observed success rate, with small errors.

### B. Experiment

The probe was scanned at 28 positions on an ex vivo human skullcap in water (about seven per quadrant, ∼5 cm from the skull), and each patch was registered at the operating point with a quadrant-bounded search. Results are given as the *discrepancy* from an AprilTag optical-tracking reference, which includes reference error, alongside the *cross-camera spread*, a lower bound on that error. As the spread approaches the simulation thresholds, only gross mislocalisations (*e*_*t*_ ≥ 10 mm or *e*_*R*_ ≥ 10°) counted as failures. Registration succeeded at 21 of 28 positions (75%; 95% CI 57–87%; Fig. 9, Table II). At successful positions, the median discrepancy between registered and reference poses was 4.40 mm [IQR 2.88– 5.77] and 2.03° [1.36–3.30], against a median cross-camera spread of 1.91 mm [0.79–2.73] and 0.35° [0.24–0.43]: about twice the spread in translation and six times in rotation. Eight of the 21 successful positions met the simulation criterion (*e*_*t*_ < 3 mm, *e*_*R*_ < 3°).

**TABLE II.** Experimental discrepancy between ultrasound-registered and optical-tracking reference probe poses (ex vivo skullcap), as median [IQR]. Successful: *e*_*t*_ < 10 mm AND *e*_*R*_ < 10° . Spread: cross-camera spread, a lower bound on reference error.

|  |  | Translation (mm) |  | Rotation (°) |  |
| Positions | *n* | Discrepancy | Spread | Discrepancy | Spread |
|---|---|---|---|---|---|
| All | 28 | 4.77 [2.98–8.21] | 2.15 [1.24–2.74] | 2.60 [1.54–4.92] | 0.31 [0.15–0.43] |
| Successful | 21 | 4.40 [2.88–5.77] | 1.91 [0.79–2.73] | 2.03 [1.36–3.30] | 0.35 [0.24–0.43] |

**Fig. 9.**
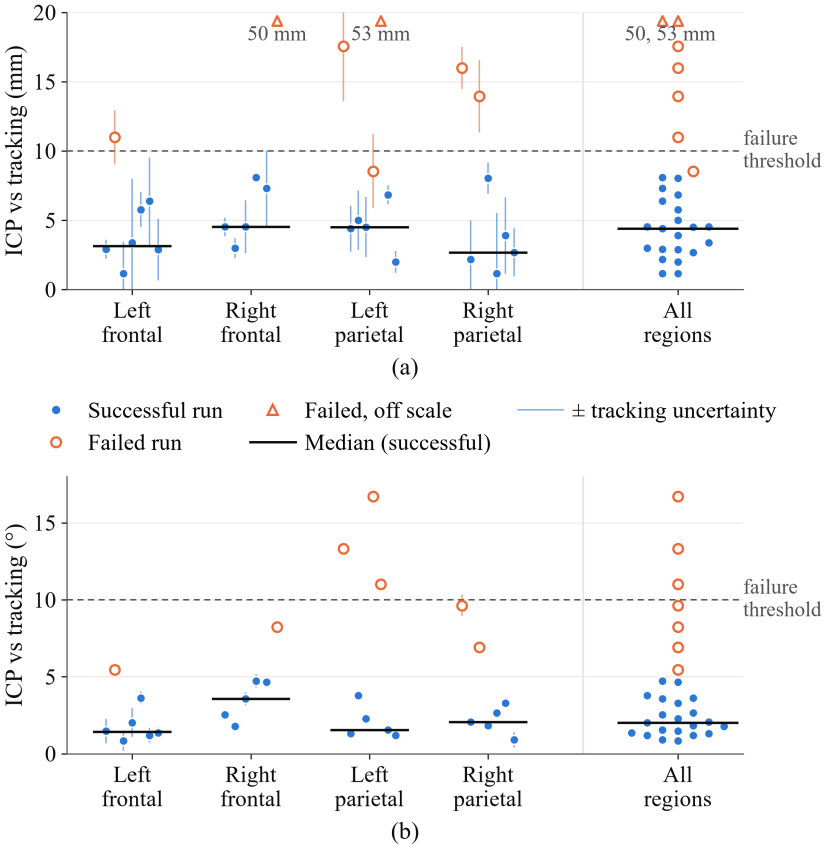
Discrepancy between ultrasound-registered and optical-tracking reference probe poses at 28 positions on an ex vivo skullcap, by skull quadrant: (a) translation and (b) beam-axis angle at the probe origin. Filled blue circles: successes; open orange circles: failures (***e***_***t***_ **≥** 10 mm or ***e***_***R***_ **≥** 10°, dashed lines); orange triangles: failures beyond the axis range, with values. Vertical blue bars: cross-camera spread of the reference, a lower bound on its error. Black lines: median of successes.

By region, success was 6/7 (left frontal), 5/6 (right frontal), 5/8 (left parietal) and 5/7 (right parietal). Median discrepancies at successful positions ranged from 2.7 mm (right parietal) to 4.5 mm (right frontal and left parietal), and from 1.4° (left frontal) to 3.5° (right frontal). Two of the seven failures were gross mislocalisations (*e*_*t*_ of 50 and 53 mm), in which ICP converged to a different part of the skull while the cameras agreed closely (Fig. 10(c)). The other five lay closer to the threshold (8.6–17.6 mm, 5.5–16.7°). Of all seven failures, four exceeded only the translation threshold, one only the rotation threshold, and two both. Fig. 10(a)–(b) show representative successes (*e*_*t*_ 2.9 and 2.7 mm; *e*_*R*_ 1.4 and 0.9°).

**Fig. 10.**
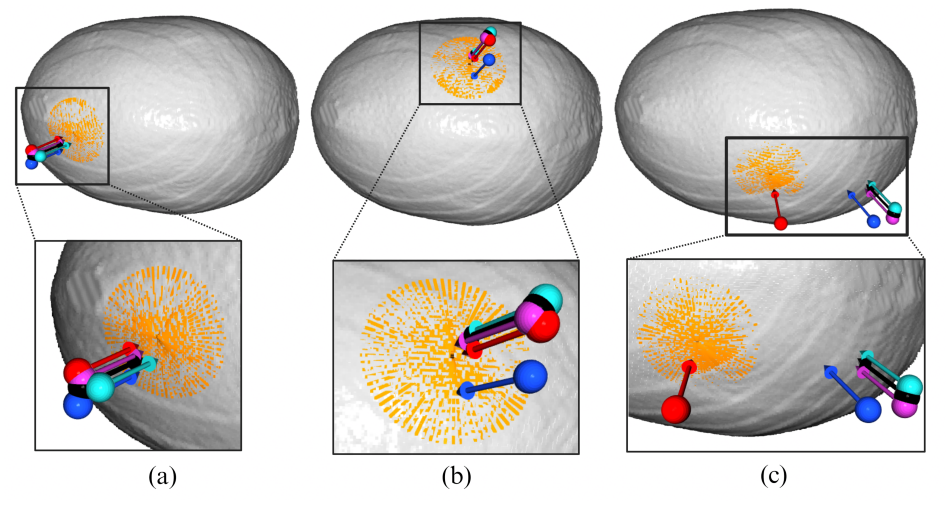
Example experimental registrations of ultrasound patches to the CT skull, viewed from above. Grey: CT skull. Orange: ultrasound surface points. Spheres: probe origin; arrows: probe axis. Magenta, cyan, blue: cameras 0, 1, 2. Black: reference pose (fused from retained cameras). Red: registered pose. (a) All cameras retained; registration discrepancy ***e***_***t***_ 2.88 mm, ***e***_***R***_ 1.36°; cross-camera spread 2.22 mm, 0.35°. (b) Camera 2 rejected as an outlier; registration discrepancy ***e***_***t***_ 2.68 mm, ***e***_***R***_ 0.91°; cross-camera spread 1.74 mm, 0.49°. (c) Camera 2 rejected; ICP converged to the wrong location; registration discrepancy ***e***_***t***_ 53.02 mm, ***e***_***R***_ 11.01°; cross-camera spread 2.29 mm, 0.11°.

## IV. Discussion

This study shows that an ultrasound probe can be localised on the skull, without markers on the patient, by registering a small patch of skull surface it images to a CT-derived model. In simulation, about 90% of registrations at the default settings were within 3 mm and 3° of the true pose; ex vivo, 75% succeeded, agreeing with optical tracking to a median of 4.4 mm and 2.0°. The main practical limits are sampling density, patch size and surface-detection quality.

### A. Design trade-offs

Denser sampling (smaller *θ*) and larger patches gave more distinctive surfaces and higher success, with no clear gain below *θ ≈* 10°, so finer angle steps do not improve performance but do increase acquisition times. Larger patches also ran faster, but need a wider aperture, a wider emission angle or a greater probe-to-skull distance. Step size and *N*_angle_ trade computation against the quality of the ICP initialisation; when too coarse, registrations failed outright, because no initial pose was close enough, rather than becoming gradually less accurate.

Bounding the search to one quadrant cut runtime fourfold but did not improve success or accuracy, suggesting that simulated failures arose from ambiguity close to the true position rather than matches to distant parts of the skull. Bounding is therefore worth using for speed, not robustness.

### B. Experimental performance

Ex vivo, registration also worked on patches reconstructed from real ultrasound, with speckle, reverberation and imperfect surface extraction, in all four regions. The experimental discrepancies are larger than the simulated errors, but each combines registration error with reference error, of which the cross-camera spread is only a lower bound (Section II-H.1). For translation, the reference can plausibly account for a substantial share. The lever arm also contributes: errors are evaluated at the probe origin, about 5 cm from the patch, so a 2° rotation alone displaces it by about 1.8 mm. The rotational discrepancy, about six times the spread, is harder to explain this way, and is consistent with a small, smooth patch constraining orientation less well than position, as also reported by Zangabad et al. [44]. Without a more accurate reference, however, the two error sources cannot be separated.

### C. Sampling density

With two orthogonal planes (*θ* = 90°), only 12% of registrations succeeded, against 89% at 5°: each profile constrains the surface only along its own line, leaving a sparse patch free to tilt, whereas dense sampling yields a surface whose curvature constrains orientation. Zangabad et al. [44] likewise found that two orthogonal planes constrained translation well but rotation poorly, although their profiles were noise-free and their test poses lay within 10 mm and 5° of the array centre, whereas ours included realistic noise and a quadrant-wide search. The approaches are complementary: a dense local patch could be fused with sparse pulse-echo data from a therapy array.

### D. Limitations

#### Single skull, ex vivo

We used one skullcap in water, without scalp, soft tissue or patient motion. Registration depends on how distinctive the local skull shape is, which varies between skulls and regions, so the results may not carry over to other skulls. Soft tissue would alter the imaging conditions, and motion would add error not captured here; O’Reilly et al. [41] observed a clear skull echo through ex vivo scalp on a single channel, but registration through scalp has not been tested. Acquisition also relied on a robot rotating the probe precisely about its axis; to avoid use of robotics, a motorised mount or a matrix array could be used (Section IV-E).

#### Small footprint, planar probe

The P4-2v footprint is about 2 cm, so diverging waves were needed to widen its field of view, requiring a large stand-off and risking artefacts at wider divergence. Because the probe is planar, the patch must be built by rotating it; with *θ ≤* 10° this is slow, can introduce errors and requires the patient to stay still. A larger matrix array would address both issues.

#### Reference accuracy

The AprilTags had to stay above the water, far from the skull and probe. This long lever arm amplifies small tracking errors, and errors common to all cameras are unquantified. This is why a wider failure threshold was used experimentally, and why the experimental discrepancies bound, rather than measure, registration error.

#### Simulation scope

The simulated noise was independent between points, whereas real errors are likely spatially correlated and may harm registration more. Parameters were varied one at a time, so interactions, for example between *D* and *s*, were not examined. Applications that need tighter accuracy than 3 mm/3° would see lower success rates, although perhaps not significantly as all *e*_*t*_ and *e*_*R*_ medians were below 1 mm and 0.5° respectively. The code was not optimised for speed, so runtimes are useful for comparing settings rather than as absolute values.

### E. Future work

The next steps are to test on more skulls, to add scalp and soft tissue in phantoms and then in vivo, and to use a more accurate reference, such as submersible markers or CT-visible fiducials fixed to the skull, so that registration accuracy can be measured rather than bounded. Beyond registration accuracy, a focused ultrasound experiment would measure the targeting error at the focus directly, showing how registration error carries through to the delivered therapy. Registering several patches together, or using a larger aperture to increase *D*, should improve success over smooth regions such as the parietal bone; GPU-parallel ICP would bring runtimes towards real time; and a joint parameter sweep would capture interactions between parameters.

Estimating the inner surface and thickness from the same data, using the pulse-echo methods outlined in Section I, could remove the need for a planning CT; combined with the volumetric patch reconstruction presented here, this would give a fully CT-free pipeline. Finally, integrating imaging elements into the therapy array would co-register the imaging and therapy frames by design, and matrix arrays could acquire the patch volumetrically without rotating the probe.

## V. Conclusion

We have presented an ultrasound-based neuronavigation method for localising a conventional clinical ultrasound probe on the skull using only its own images without external tracking. Simulations showed that reliable self-localisation requires a patch of at least 40 mm, inter-plane spacing of at most 10°, surface detection accurate to about 0.5 mm, at least four initial rotations and a test-point spacing of at most half the patch diameter. At the operating point (40 mm, 5°), 90% of registrations fell within 3 mm and 3° of the true pose, against 12% with two orthogonal planes, and restricting the search to the known skull quadrant cut runtime fourfold, to under 1 s. In a proof-of-concept experiment on an ex vivo human skullcap, registration succeeded at 21 of 28 positions, with median discrepancies from an optical tracking reference of 4.4 mm and 2.0°, which bound rather than measure the registration error.

These results suggest that probe localisation for tFUS could be achieved with ultrasound imaging alone, removing the need for external tracking of the probe and patient. Future work will test the method on diverse skulls, through scalp and soft tissue, and against a more accurate reference, and will move towards real-time operation with matrix or integrated imaging-therapy arrays.

## Acknowledgment

We thank D. James and G. Nantharatnam for their technical support with specimen preparation and experimental activities, D. Hodson for help with CT scanning, and V. Vitiello for facilitating access to human tissue and overseeing regulatory compliance and governance. Thanks to ARIA for ongoing support and feedback on the project.

